# Sensorimotor GABA and corticospinal input-output computations during goal-directed action preparation

**DOI:** 10.64898/2026.12.15.774414

**Authors:** Corey G. Wadsley, Chris Horton, Georg Oeltzschner, Thuan Nguyen, Richard Anthony Edward Edden, Ian Greenhouse

**Affiliations:** Department of Human Physiology and Institute of Neuroscience, University of Oregon, Eugene, Oregon, USA; School of Exercise, Sport and Rehabilitation Sciences, The University of Auckland, Auckland, NZL; The Russell H. Morgan Department of Radiology and Radiological Science, Johns Hopkins University School of Medicine, Baltimore, Maryland, USA; School of Public Health, Portland State University-Oregon Health and Science University, Portland, Oregon, USA; F.M. Kirby Research Center for Functional Brain Imaging, Kennedy Krieger Institute, Baltimore, Maryland, USA

## Abstract

Gamma-aminobutyric acid (GABA) serves a modulatory role in input-output (I/O) functions across the cortex. Adjustments in corticospinal (CS) I/O gain and inhibition support goal-directed action preparation in humans. The present study tested whether GABA concentrations in human sensorimotor cortex are related to context-dependent changes in CS I/O computations during action preparation. Magnetic resonance spectroscopy was used to estimate GABA co-edited with macromolecules (GABA+) and glutamate+glutamine (Glx) concentrations in left and right sensorimotor cortices and an occipital control region. In the same participants, transcranial magnetic stimulation was applied during instructed-delay reaction time tasks to characterize CS I/O computations during three action preparation contexts, defined by the task relevance of the stimulated motor representation. Sensorimotor GABA+ was positively correlated between hemispheres but was lower in the dominant than nondominant hemisphere. Goal-directed action preparation was marked by a mixture of context-dependent multiplicative gain changes and additive shifts in CS I/O. However, sensorimotor GABA+, Glx, or their ratio did not account for inter-individual variability in CS I/O at rest or during action preparation. Instead, the GABA+/Glx ratio in the sensorimotor cortex contralateral to the responding hand predicted faster premotor but not motor reaction times. Together, these findings indicate that intrinsic sensorimotor GABA+ content does not determine the extent of CS I/O modulation during goal-directed action preparation, but the balance of GABA+ to Glx may contribute to the speed of action preparation.

## Introduction

Gamma amino-butyric acid (GABA) serves important modulatory roles in the nervous system (Bettler et al., 2004; Craig & McBain, 2014; Farrant & Nusser, 2005; Ferguson & Cardin, 2020; Mody et al., 1994; Otis & Mody, 1992; Watanabe et al., 2002; Werhahn et al., 1999). For example, GABA regulates input-output (I/O) properties of layer V excitatory neurons in sensorimotor (SM) cortex which influence muscle activity via the corticospinal (CS) pathway (Kujirai et al., 1993; Perez & Cohen, 2008; Perez et al., 2007; Stroud et al., 2018; Werhahn et al., 1999). During human goal-directed action preparation, the I/O gain within CS projections to prepared muscles increases while projections to noninvolved muscles are additively inhibited (Wadsley et al., 2025). The mixture of gain and additive computations may enhance the contrast between selected and background motor representations to increase signal-to-noise within the motor system (Georgopoulos & Stefanis, 2007; Greenhouse, 2022; Greenhouse et al., 2015). Importantly, cortical I/O computations are hypothesized to depend on GABAergic mechanisms (Ayaz & Chance, 2009; Chance et al., 2002; Ferguson & Cardin, 2020; Katzner et al., 2011; Stroud et al., 2018). Therefore, cortical GABAergic inhibition in SM may be essential to healthy action preparation by facilitating I/O computations of CS projections.

Most evidence for the role of GABAergic mechanisms in gain and additive computations comes from studies of sensory systems in animals. In the cat primary visual cortex (V1), GABA_A_ inhibition influences neuronal response gain (Katzner et al., 2011). Specific inhibitory interneuron subtypes are associated with gain and tuning adjustments to enhance the contrast between representations in mouse V1 (Lee et al., 2012). Similar influences of GABA on gain and additive inhibition are observed in other sensory systems. Flat, widespread inhibition is associated with bandwidth tuning in the awake mouse primary auditory cortex (Li et al., 2019). Damping effects of feedforward inhibition support tuning of whisker deflection direction in mouse barrel cortex (Pinto et al., 2003; Wilent & Contreras, 2005). Relatedly, I/O gain of layer V pyramidal neurons in rat somatosensory cortex is regulated by a subset of potent inhibitory dendritic inputs (Murayama et al., 2009). Notably, at the cellular level, gain modulation of pyramidal neurons is influenced differently depending on the location of the inhibitory synapse (Pouille et al., 2013). The extant literature indicates inhibition in sensory systems can be widespread or selective to mediate gain and additive computations. However, it remains uncertain whether GABAergic inhibition in the motor system serves similar roles.

*In vivo* GABA concentrations within target brain regions can be measured noninvasively using a specialized ^1^H magnetic resonance spectroscopy (MRS) technique (Puts & Edden, 2012). MRS is sensitive to the total GABA content within a measurement voxel and has been interpreted to capture GABAergic tone (Stagg, Bachtiar, et al., 2011) which correlates with physiological and behavioral measures in humans. For example, MRS-derived GABA concentrations in human V1 correlate with behavioral measures of orientation discrimination (Edden et al., 2009; Yoon et al., 2010), consistent with the idea cortical GABA enhances neural representations. We propose a similar relationship may exist in the motor system with SM GABA concentrations relating to patterns of contrast enhancement within the CS pathway during goal-directed action preparation. Current evidence indicates MRS-derived GABA concentrations correlate with CS I/O gain measured at rest using transcranial magnetic stimulation (TMS) to elicit motor evoked potentials (MEPs) (Greenhouse et al., 2017; Stagg, Bestmann, et al., 2011). However, whether context-dependent adjustments in CS gain and additive inhibition also correlate with intrinsic SM GABA content has not been investigated.

In the present study, we tested whether SM GABA relates to CS I/O computations during goal-directed action preparation in human participants. We hypothesized that SM GABA would be positively associated with the extent of CS I/O gain modulation and additive inhibition, such that a greater GABAergic inhibitory tone allows for greater separation of selected from nonchosen motor representations. To evaluate this hypothesis, we measured SM GABA concentrations with MRS in both hemispheres and the occipital cortex bilaterally. In the same individuals, we applied TMS over primary motor cortex (M1) to probe CS I/O computations of a target hand motor representation during instructed-delay reaction time (IDRT) tasks. A model-fitting approach was used to characterize CS I/O gain modulation and additive inhibition and its relationship with GABAergic inhibition.

## Methods

### Participants

Forty-two young, neurologically healthy adults volunteered to participate in a study approved by the institutional review board of the University of Oregon. Participants provided written informed consent and were screened for TMS and magnetic resonance imaging (MRI) contraindications before data collection. Data were first collected at a TMS session and then an MRI session which lasted 2.5 and 1 hours on average, respectively (*M* = 18.6 days apart). Five participants with high resting motor thresholds (≥60% maximum stimulator output) were excluded as the TMS I/O protocol was unfeasible. Nine participants completed the TMS session but declined to return for the MRI session. One participant did not complete the MRI session due to nausea. Eight participants, whose data were included in a previous study with an identical TMS session (Wadsley et al., 2025), returned for the MRI session in the current study. Seven left-handed participants were excluded from the formal analysis, leaving a final sample size of 28 right-handed participants (14 females, 14 males; mean age 20.0 yrs, range 18 to 36 yrs).

### MRI session

MRI scans were acquired using a Siemens 3T Prisma system with a 32-channel head coil at the Lewis Center for Neuroimaging at the University of Oregon. Participants were positioned head-first, supine in the scanner and instructed to remain awake and at rest during scanning. A sagittal T1-weighted MPRAGE was acquired (TR/TE = 2500/3.43 ms, GRAPPA factor of 2, 7° flip angle, 176 slices, slice thickness 1.0 mm, FoV Read 256 mm, FoV Phase 100%, TA = 5:59 min) and resliced in the coronal and axial planes to facilitate voxel placement based on anatomical landmarks. MRS-derived spectra were acquired from three voxels positioned in the right SM (RSM), left SM (LSM), and occipital (OCC) cortices in that order. All voxels were 25 mm^3^. The SM voxels were centered over the hand knob, in plane with the scanner coordinates, spanning M1, the central sulcus, and S1. The OCC voxel was centered over the midline with the ventral voxel surface dorsal and parallel to the straight sinus as viewed from the mid-sagittal plane. When possible, the voxels were positioned at least 5 mm from the cortical surface to limit contamination from signals outside the brain.

For each voxel, shimming was performed using the automated ‘GRE_brain’ routine with additional manual adjustments to first-order shims as needed. The shimming routine was repeated until the lowest possible line width was obtained. Consecutive test and re-test MEGA-PRESS scans were acquired (TR/TE = 2000/68 ms, 4 preparation scans, 90° flip angle, 200 averages, weak water suppression 50 Hz bandwidth, edit frequency 1.90 ppm, 47 Hz edit pulse bandwidth, edit mirror frequency 4.68 ppm, delta frequency -1.70 ppm, TA = 6:48 min) from each voxel using the Siemens single-voxel spectroscopy sequence. The back-to-back acquisitions facilitated the evaluation of within session reliability and resulted in a total of 400 averages per VOI. An additional PRESS scan without water suppression was acquired (TR/TE = 1500/35 ms, 4 preparation scans, 90° flip angle, 64 averages, delta frequency = 1.70 ppm) from each voxel and used for quantification. TWIX format data were exported for offline analysis.

### TMS session

CS I/O to the left first dorsal interosseous (FDI) muscle was assessed with single-pulse TMS using a MagStim 200^2 stimulator (MagStim Ltd). A 70 mm figure-of-eight coil was positioned to induce posterior-to-anterior flowing current in right M1. Bipolar Ag-AgCl surface electrodes (Delsys Incorporated) were placed over the FDI to record MEPs, over the C3 vertebra to record TMS artifacts, and over the left ulnar styloid process as an electrical ground. Additional electrodes were placed over the right FDI and right abductor digiti minimi to record muscle responses during the behavioral tasks. Electromyographical (EMG) activity was amplified (×1000), bandpass filtered (20 – 450 Hz), and sampled at 5000 Hz with a Bagnoli-8 amplifier (Delsys Incorporated) connected to a BNC-2090A terminal block (National Instruments).

The motor hotspot for eliciting MEPs in the left FDI was identified and marked on the scalp at the start of the TMS session. Resting motor threshold (RMT) was then determined by finding the minimum percentage of maximum stimulator output (%MSO) required to elicit an MEP amplitude of at least 0.05 mV using a maximum-likelihood parameter estimation by sequential testing strategy (mean RMT 46.4 %MSO, range 34 to 58 %MSO). TMS was administered across a range of stimulation intensities relative to a participant’s RMT (90, 110, 130, 150, and 170 %) to derive CS I/O curves. Each intensity was repeated 14 times and intermixed randomly.

Goal-directed action preparation was assessed using two-choice instructed-delay reaction time (IDRT) tasks (Figure 1A). Participants were seated comfortably with their hands palm-down and shoulder-width apart on a table surface. The task was presented on an ASUS TUF Gaming VG279QM computer monitor (240 Hz refresh rate, ∼60 cm viewing distance) connected to a Windows desktop computer with an NVIDIA GeForce RTX 3070 graphic card. The task was designed using Psychtoolbox-3 integrated with MATLAB (R2023a; The MathWorks) and custom Makey Makey (v.1.2; Joylabz) response boards. Stimuli were synchronized with task equipment through an analog-to-digital data-acquisition module (PCI-6620; National Instruments). Accurate timing was verified offline using photodiode data collected from the top-right of the computer monitor during task presentation.

**Figure 1:**
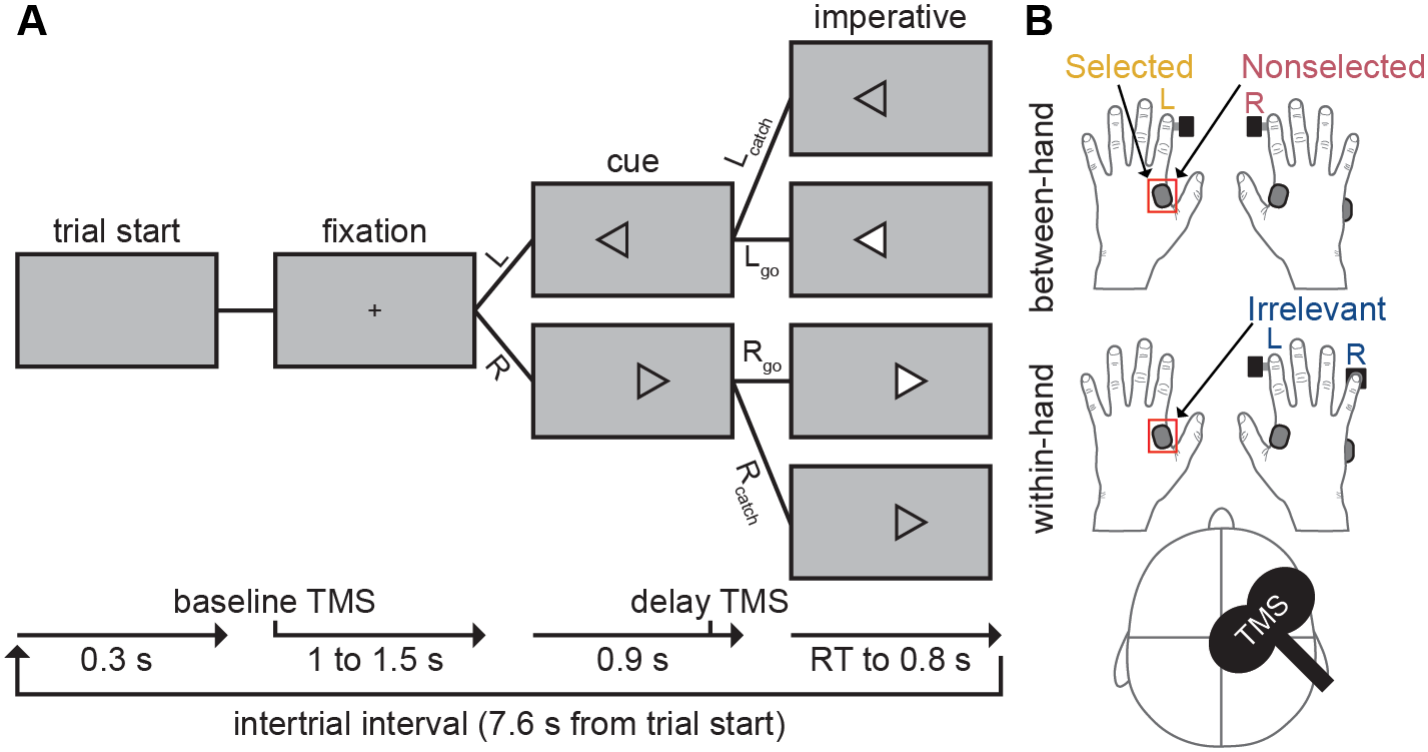
Assessment of human corticospinal input-output during instructed-delay reaction time (IDRT) tasks. **A**. Each trial in the IDRT started with a fixation cue, after which a warning cue appeared to instruct the forthcoming response. The imperative stimulus then appeared and remained on screen until a button press was registered or the trial period elapsed. Participants were instructed to relax during the fixation period, to prepare but not execute the instructed response during the cue period, execute the response as fast as possible during the imperative period, and to rest during the intertrial intervals. Transcranial magnetic stimulus (TMS) was delivered at fixation onset or 100 ms prior to the imperative stimulus. A subset (8%) of catch trials were included to discourage participants from responding prematurely in anticipation of the imperative stimulus. **B**. Two IDRTs were used where the choice alternatives were the left and right index fingers (between-hand task) or right index and pinky finger (within-hand task). Each choice variation contained 238 trials distributed across 4 blocks evenly for left and right choice alternatives.

The TMS I/O protocol was performed at rest and during the between-hand and within-hand IDRT tasks (Figure 1B). During rest, the TMS protocol was performed while participants passively viewed the computer screen before the IDRT tasks started (2 blocks x 35 trials). During the IDRT tasks, the TMS protocol was performed at baseline (onset of fixation cue) and during action preparation (100 ms before the imperative stimulus) for each response option. The above design enabled CS I/O to the left FDI to be assessed during out-of-task rest, in-task rest (baseline), and when the left index finger was never a choice alternative (irrelevant context), a choice alternative but not instructed on the current trial (nonselected context), or a choice alternative and instructed on the current trial (selected context).

### Data preprocessing

MRS data from the MRI session were processed using the Osprey toolbox (Oeltzschner et al., 2020; version 2.9.6) using standard routines with receiver-coil-combination, robust spectral registration (Mikkelsen et al., 2020), phase correction, and removal of residual water. Spectra were modelled using a simulated basis set, and co-edited 3 ppm macromolecule signals parameterized with the *3to2MMsoft* option as described elsewhere (Zollner et al., 2022). Voxel co-registration and tissue segmentation was performed using SPM 12 routines. Signal-to-noise ratio (mean LSM: 107.8, RSM: 119.9, OCC: 98.4) and full-width-half-maximum (mean LSM: 4.62 Hz, RSM: 4.72 Hz, OCC: 5.71 Hz) were calculated to support visual inspection of spectra quality. Test and re-test spectra were averaged in the case both appeared acceptable. Spectra from only one scan was used in the case one scan did not appear appropriate for quantification (LSM: 24 test-and-retest, 3 test-only, 1 retest-only; RSM (22 test-and-retest, 4 test-only, 2 retest-only; OCC 25 test-and-retest, 3 test-only).

EMG data from the TMS session were preprocessed using the VETA toolbox (Jackson & Greenhouse, 2019) in MATLAB. EMG events of interest (agonist bursts, TMS artifacts, MEPs) were automatically marked (*findEMG*.*m*) and manually adjusted (*visualizeEMG*.*m*) to ensure accuracy. TMS trials contaminated with excessive noise or root mean square EMG activity above 50 µV in a -60 to -10 ms pre-TMS window were then removed (*M* = 4.0% of trials). Peak-to-peak MEP amplitude was calculated in the remaining trials and winsorized using Tukey fences at 1.5 times the interquartile range, separately for each stimulation intensity (*M* = 5.4 % of trials). This approach was used to maximize trial counts for I/O curve fitting while accounting for variability in MEP amplitudes at matched TMS intensities, independent of preparation context.

CS I/O curves were derived using a Levenberg-Marquardt nonlinear least squares solver in *R* (*nlsLM*). A modified three-parameter Boltzmann sigmoid function (Heusser et al., 2021) was used to model the nonlinear relationship between TMS intensity and MEP amplitude (Kukke et al., 2014):

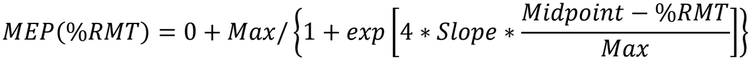

where MEP(%RMT) is the predicted MEP peak-to-peak amplitude at a given TMS intensity, calculated as a function of Max (upper plateau), Midpoint (inflection point), and Slope (maximum rate of change) I/O parameter estimates. The lower plateau of CS I/O was constrained to 0 mV for greater biological plausibility (i.e., MEP amplitude cannot be negative and should be 0 mV at 0% RMT).

Participant-by-condition curves were fitted separately to capture CS I/O at pre-task rest, in-task rest, and irrelevant, nonselected, and selected action preparation contexts. Initial parameter estimates were set to mean MEP amplitude at 170% RMT for Max, the linear gradient between the two simulation intensities with the largest MEP increase for Slope, and the average between the two stimulation intensities with the largest MEP increase for Midpoint. Parameter estimates were bound to the minimum and maximum theoretical values for observable MEPs up to 10 mV (Max: 0.05 to 10 mV; Slope: 0 to 10 mV/%RMT; Midpoint: 100 to 10000 %RMT).

Premotor reaction time (RT_premotor_) was calculated as the time between an imperative stimulus photodiode event and onset of a marked EMG agonist burst. Motor reaction time (RT_motor_) was calculated by subtracting RT_premotor_ from the reaction time measured by the registered button press relative to imperative stimulus onset. RT_premotor_ values were removed when faster than 100 ms or slower than 800 ms to remove premature and late responses (*M* = 10.1% of trials). RT_motor_ values were removed when faster than 50 ms or slower than 700 ms as these would be outside a realistic range (*M* = 12.5% of trials).

### Dependent measures

For MRS dependent measures, quantitative estimates of the levels of GABA co-edited macromolecules (henceforth referred to as GABA+) and of the levels of glutamate and glutamine (henceforth referred to as Glx) were calculated and referenced to the unsuppressed water signal using the Gasparovic tissue and relaxation correction method. Both estimates were derived from the fit to the GABA-edited difference spectrum. To index the balance between inhibitory and excitatory metabolites, a log(GABA+/Glx) ratio was computed, where positive values indicate greater inhibitory dominance (GABA+ > Glx) and negative values indicate excitatory dominance (Glx > GABA+). GABA+, Glx, and log(GABA+/Glx) were computed for LSM, RSM, and OCC voxels of interest separately.

For TMS dependent measures, parameter estimates of Max, Midpoint, and Slope were derived from left FDI MEP I/O curves for each stimulation condition (pre-task rest, in-task rest, irrelevant, nonselected, and selected) separately. Mean pre-TMS root mean square EMG activity was also calculated for each stimulation condition separately. To determine preparation-related changes in CS I/O computations, modulation indices were computed as log-ratios relative to in-task rest to obtain ΔMax, ΔMidpoint, and ΔSlope for Irrelevant, Nonselected, and Selected preparation contexts. For reporting purposes, group-level modulation indices were back-transformed to represent the geometric mean percentage change.

For behavioral dependent measures, mean Catch trial and Go trial success were calculated as the percentage of trials where the instructed response was correctly withheld or pressed, respectively. Median RT_premotor_ and RT_motor_ was calculated for between-hand left responses to match the primary agonist for CS I/O analyses (i.e., left FDI).

### Statistical analyses

Statistical analyses were performed using R software (version 4.5.1; R Core Team, 2025). Group-level linear mixed-effects models were performed using the restricted maximum likelihood method and participant specificity serves as a random intercept (lme4 package; Bates et al., 2015). P-values for fixed effects and pairwise post-hoc comparisons were obtained using estimated marginal means (emmeans package; Lenth & Piaskowski, 2026) and the Kenward-Roger approximation for degrees of freedom (Kenward & Roger, 1997). The alpha level was set to 0.05 for statistical significance with the Benjamini-Hochberg method to control the false discovery rate at 5% where appropriate (Benjamini & Hochberg, 1995). Shapiro-Wilk tests of dependent measures (Shapiro & Wilk, 1965) and visual inspection of residual plots were used to assess normality and homoscedasticity. Where appropriate, dependent measures were transformed using the Yeo-Johnson procedure to better satisfy statistical assumptions (Yeo & Johnson, 2000). In-text data are presented as the non-transformed dependent measure mean ± SD unless otherwise specified.

To test if metabolite content was linearly associated between sensorimotor or occipital cortices, Pearson correlations were computed between each pair of Region (left SM, right SM, OCC) for GABA+, Glx, and log(GABA+/Glx) measures separately. To test if metabolite content differed between sensorimotor or occipital cortices, GABA+, Glx, and log (GABA+/Glx) were assessed in a linear mixed-effects model with a fixed effect of Region (left SM, right SM, OCC).

To test if resting CS I/O parameters differed across setting, Max, Midpoint, and Slope were assessed in a linear mixed-effects model with a fixed effect of Condition (pre-task rest, in-task rest). To test if CS I/O changed during action preparation, paired t-tests were computed between each Context (Irrelevant, Nonselected, Selected) and in-task rest (i.e., Baseline) for Max, Midpoint, and Slope parameters separately. To test if preparation-related modulation differed between action preparation contexts, ΔMax, ΔMidpoint, and ΔSlope were assessed in a linear mixed-effects model with a fixed effect of Context (Irrelevant, Nonselected, Selected). To verify pre-stimulation muscle activity did not vary across stimulation conditions, pre-TMS RMS EMG was assessed in separate linear mixed-effects models with a fixed effect of Condition (pre-task rest, in-task rest) and Context (Irrelevant, Nonselected, Selected) to match the CS I/O parameter models above.

A series of linear regression models were used to test whether SM metabolite content was associated with CS I/O parameters or behavioural measures. GABA+, Glx, and log(GABA+/Glx) were tested separately as predictor variables across three model specifications: 1) RSM-alone, 2) RSM with LSM included as a covariate, and 3) RSM with OCC included as a covariate. Predictor variables were z-scored in all models, and the coefficient for RSM metabolite content was the primary parameter of interest. These models allowed us to assess whether associations with outcome measures were attributable to RSM metabolite content alone (RSM-alone), independent of metabolite content in the homologous contralateral SM region (RSM + LSM), or independent of metabolite content in a non-motor control region (RSM + OCC). Multicollinearity among models with multiple predictor variables was assessed using variance inflation factors (VIFs). Outcome measures included pre-task rest I/O parameters (Max, Midpoint, Slope), the log-difference in selected versus irrelevant I/O parameters, and left-hand RT_premotor_ and RT_motor_.

## Results

### MRS

A summary of MRS dependent measures is presented in Figure 2. Ternary plots of tissue segmentation indicated similar tissue composition between LSM and RSM. In contrast, OCC tended to contain a greater proportion of grey matter relative to white matter, while cerebrospinal fluid content was comparable across all regions. For inter-regional correlations, there was evidence of a significant linear relationship in GABA+ between LSM and RSM (*R*_26_ = 0.75, *P* < 0.001), LSM and OCC (R_26_ = 0.46, *P* = 0.021), but not RSM and OCC (*R*_26_ = 0.31, *P* = 0.106). There was no evidence of significant linear relationships in Glx or log(GABA+/Glx) between Regions (all *P* > 0.223). For inter-regional differences, there was a significant effect of Region on GABA+ (*F*_2,54_ = 15.49, *P* < 0.001), explained by greater content in OCC than LSM (*F*_1,54_ = 30.48, *P* < 0.001) and RSM (*F*_1,54_ = 11.4, *P* = 0.002), which also differed from each other (*F*_1,54_ = 4.59, *P* = 0.037). There was also a significant effect of Region on Glx (*F*_2,54_ = 18.89, *P* < 0.001), explained by greater content in OCC than LSM (*F*_1,54_ = 21.51, *P* < 0.001) and RSM (*F*_1,54_ = 33.79, *P* < 0.001), which did not significantly differ from each other (*F*_1,54_ = 1.38, *P* = 0.245). There was a significant effect of Region on log(GABA+/Glx) (*F*_2,52.9_ = 5.20, *P* = 0.009), explained by a higher ratio in RSM than LSM (*F*_1,53.3_ = 10.37, *P* = 0.007) but not OCC (*F*_1,53.3_ = 3.24, *P* = 0.116), which did not differ from each other (*F*_1,52.2_ = 2.11, *P* = 0.153).

**Figure 2:**
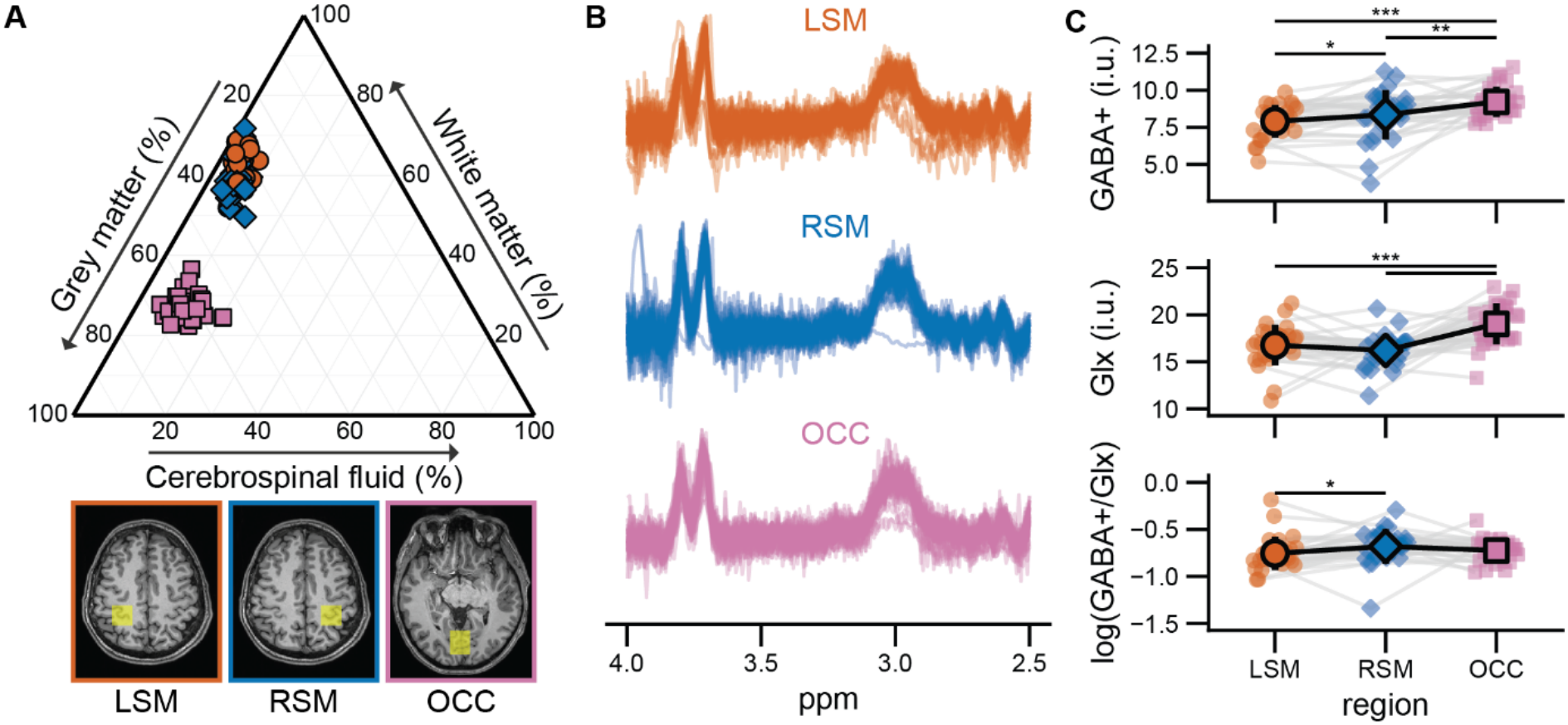
MRS results for left sensorimotor (LSM), right sensorimotor (RSM), and occipital (OCC) voxels of interest (VOI). **A**. Tissue segmentation results from SP12 displayed in a ternary plot (*top*) for each VOI, as indicated in a representative participant (*bottom*). ***B***. MRS difference spectra for each VOI and retained scan obtained via a MEGA-PRESS sequence and processed in Osprey. ***C***. Metabolite content for each VOI. Data ranges represent mean ± SD. \**P* < 0.05, \*\**P* < 0.01, \*\*\**P* < 0.001.

### CS I/O at rest and during action preparation

A summary of TMS dependent measures is presented in Figure 3. Participants performed the IDRT as expected, indicated by fast button-press RTs (389.4 ± 73.4 ms) and high success rates on Go (96.4 ± 6.1 %) and Catch (98.2 ± 7.4 %) trials. For pre-TMS muscle activity, there was no effect of Condition (Pre-task: 5.09 ± 2.27 µV, In-task: 5.23 ± 2.10 µV; *F*_1,27_ = 0.47, *P* = 0.497) or Context (Irrelevant: 5.38 ± 2.75 µV, Nonselected: 4.96 ± 1.83 µV, Selected: 5.64 ± 1.87 µV; *F*_2,54_ = 2.45, *P* = 0.096). Thus, participants’ muscles rested similarly across stimulation conditions and background muscle activity was not likely to explain the CS I/O modulation.

**Figure 3:**
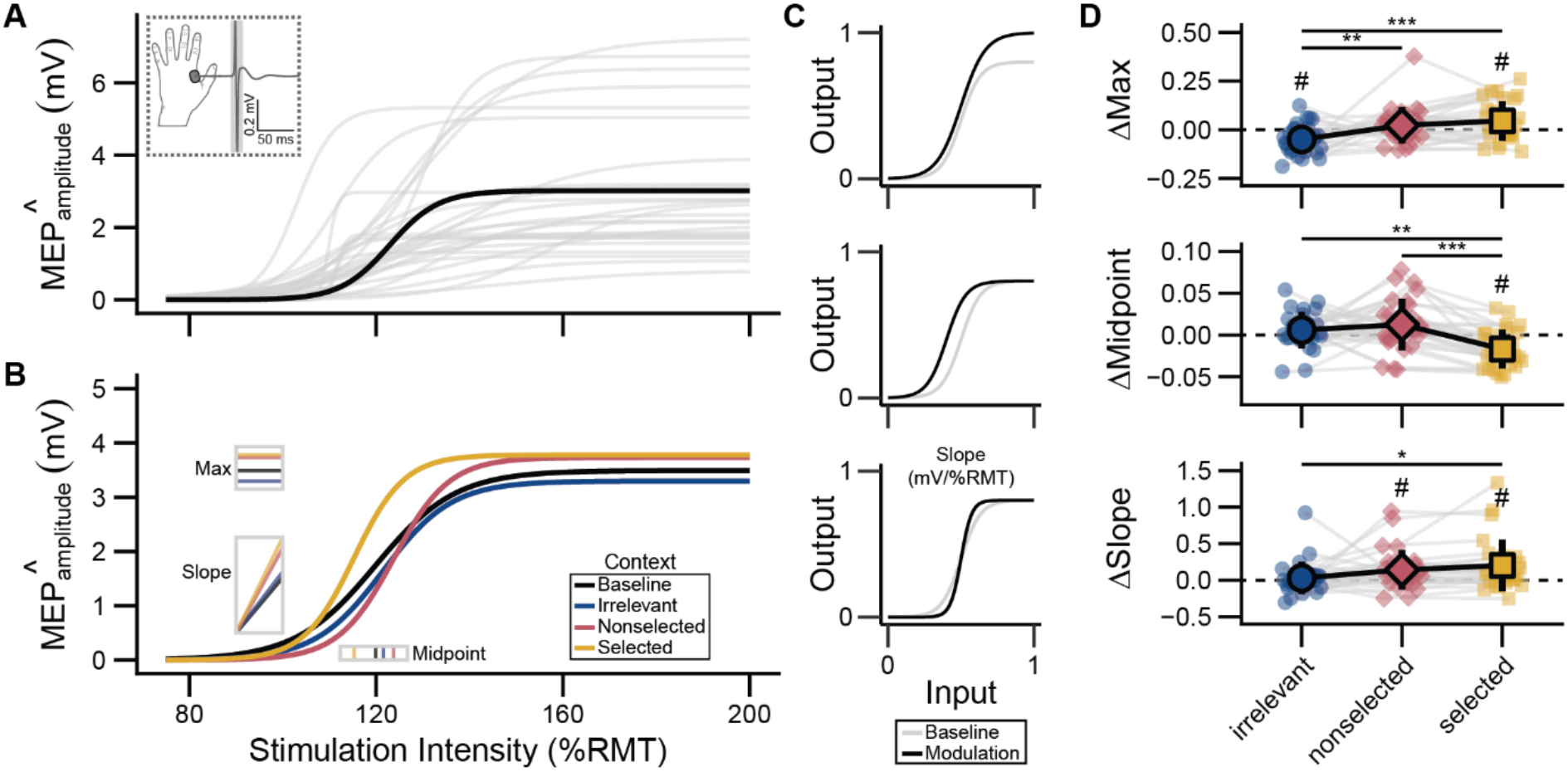
Corticospinal input-output (CS I/O) curves at rest and during goal-directed action preparation. **A**. CS I/O curves derived from pre-task rest data. Grey lines represent individual participant curves generated from fitted Boltzmann sigmoid parameters. Black line represents a curve generated from group-level parameter means. Inset indicates a representative motor-evoked potential from the left first dorsal interosseous muscle from which CS I/O curves were derived ***B***. CS I/O curves derived during an instructed-delay reaction time task. Solid lines represent curves generated from group-level parameter means for each action preparation context. Insets indicate the group-level Max, Midpoint, and Slope parameters used to generate each curve. ***C***. Schematic illustration of parameter modulation relative to Baseline for a hypothetical CS I/O sigmoid function, where each panel depicts a shift in either Max (upper plateau), Midpoint (inflection point), or Slope (maximum rate of change). ***D***. CS I/O parameter modulation across preparation contexts represented as log10 ratios relative to Baseline (i.e., in-task rest). Data ranges represent mean ± SD. \**P* < 0.05, \*\**P* < 0.01, \*\*\**P* < 0.001 pairwise differences between contexts. #*P* < 0.05 one-sample t-test against 0 (i.e., significant difference from in-task rest).

For CS I/O parameters at rest, there was a significant effect of Condition on Max (Pre-task: 3.02 ± 1.82 mV, In-task: 3.49 ± 1.90 mV, *F*_1,27_ = 4.37, *P* = 0.046), but not Midpoint (Pre-task: 122.9 ± 12.8 %RMT, In-task: 119.9 ± 13.3 %RMT, *F*_1,27_ = 3.39, *P* = 0.076) or Slope (Pre-task: 0.14 ± 0.17 mV/%RMT, In-task: 0.10 ± 0.07 mV/%RMT, *F*_1,27_ = 0.55, *P* = 0.463). This suggests that the upper range of CS excitability increases within the context of the IDRT, even between trials when participants should return to rest.

For CS I/O Max during action preparation, there was a significant decrease in Max for the Irrelevant context (-10.9%, *t*_27_ = -3.52, *P* = 0.005), an increase for the Selected context (+10.8% change, *t*_27_ = 2.35, *P* = 0.039), and no significant change for the Nonselected context (+5.2%, *t*_27_ = 1.27, *P* = 0.217). There was a significant effect of Context on ΔMax (*F*_2,54_ = 9.69, *P* < 0.001), with lesser modulation during Irrelevant compared to Nonselected (*F*_1,54_ = 11.05, *P* = 0.002) and Selected (*F*_1,54_ = 17.31, *P* < 0.001) contexts, which did not differ from each other (*F*_1,54_ = 0.70, *P* = 0.407). This indicates action preparation can result in facilitation or inhibition of the upper range of CS excitability in selected and irrelevant action preparation contexts, respectively.

For CS I/O Midpoint during action preparation, there was a significant reduction in Midpoint for the Selected context (-3.9%, *t*_27_ = -3.87, *P* = 0.002), but no significant change for the Irrelevant (+1.4%, *t*_27_ = 1.42, *P* = 0.166) or Nonselected (+3.0%, *t*_27_ = 2.16, *P* = 0.060) contexts. There was a significant effect of Context on ΔMidpoint (*F*_2,54_ = 11.74, *P* < 0.001), with greater modulation during Selected compared to Irrelevant (*F*_1,54_ = 12.73, *P* = 0.001) and Nonselected (*F*_1,54_ = 21.37, *P* < 0.001) contexts, which did not differ from each other (*F*_1,54_ = 1.11, *P* = 0.296). Thus, action preparation is supported by an additive increase of CS excitability in selected contexts.

For CS I/O Slope during action preparation, there was a significant increase in Slope for the Nonselected (+38.6%, *t*_27_ = 2.78, *P* = 0.015) and Selected (+59.3%, *t*_27_ = 3.03, *P* = 0.015) contexts, but no significant change for the Irrelevant context (+7.2%, *t*_27_ = 0.71, *P* = 0.486). There was a significant effect of Context on ΔSlope (*F*_2,54_ = 3.84, *P* = 0.028), with greater modulation during Selected compared to Irrelevant (*F*_1,54_ = 7.06, *P* = 0.031) but not Nonselected (*F*_1,54_ = 0.42, *P* = 0.521), which did not differ from each other (*F*_1,54_ = 4.05, P = 0.074). Thus, action preparation is supported by a multiplicative increase in CS excitability when a motor representation is task-relevant.

### MRS associations with action preparation

Multicollinearity was negligible across all models testing MRS associations with action preparation (all VIFs ≤ 2.28). For CS I/O parameters (Supplementary Table 1), there were no significant associations of RSM GABA+, Glx, or log(GABA+/Glx) with either Max, Midpoint, or Slope at pre-task rest (all *P* ≥ 0.125) or during action preparation (all *P* ≥ 0.299) across any model specification. For response speed (Supplementary Table 2), there were no significant associations of RSM GABA+ or Glx with RT_premotor_ in any model specification (all *P* ≥ 0.098). There were consistent but non-significant negative associations of log(GABA+/Glx) with RT_premotor_ in RSM-alone and RSM+OCC models (all β ≤ -0.037, all *P* ≥ 0.085), which reached significance in the RSM+LSM model (β = -0.052, *P* = 0.027). For RT_motor_, there were no significant associations of RSM GABA+, Glx, or log(GABA+/Glx) in any model specification (all *P* ≥ 0.081). Therefore, a greater inhibitory tone in RSM predicted faster RT_premotor_ over and above LSM (Figure 4).

**Figure 4:**
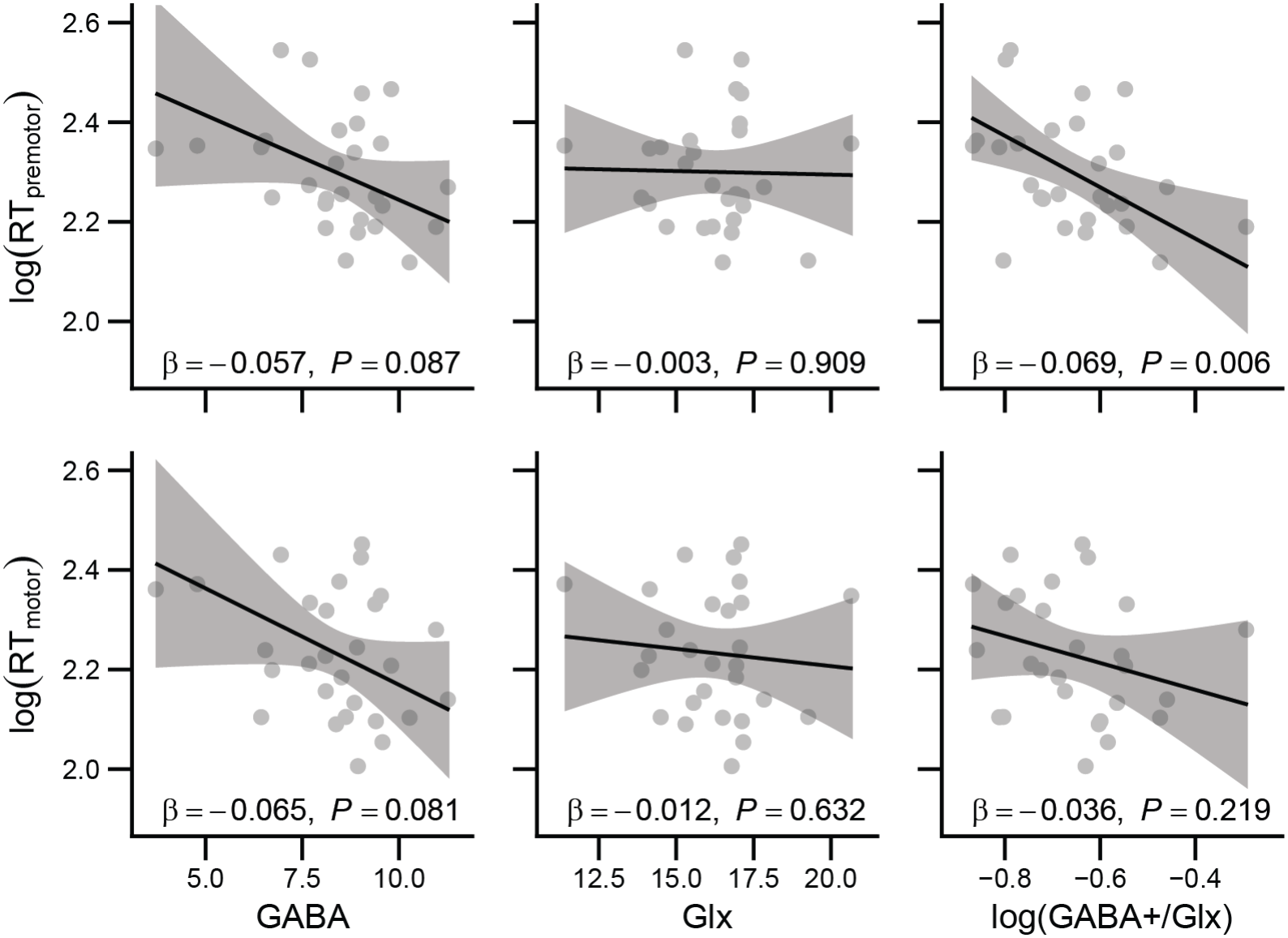
Associations between sensorimotor cortex metabolite content and contralateral hand reaction time (RT) measures. Linear regression models of the association between right sensorimotor cortex (RSM) GABA+, Glx and log(GABA+/Glx) and premotor RT (*top*) and motor RT (*bottom*). Grey points represent observed participant values. Black lines represent the estimated partial effect of RSM metabolite content after adjustment for left sensorimotor cortex metabolite content. Shaded regions indicate 95% confidence intervals. Values inset within each panel denote the standardized regression coefficient (β) and associated *P* value for the RSM predictor. One influential participant was excluded from the log(GABA+/Glx) visualizations for clarity. Sensitivity analyses confirmed that the direction and significance of the observed associations were retained following exclusion of this participant.

## Discussion

The present study examined the role of sensorimotor (SM) cortical GABA+ and Glx concentrations in corticospinal input-output (CS I/O) during goal-directed action preparation. We demonstrate that SM GABA+ is correlated between the hemispheres, with a lower inhibitory tone in the hemisphere contralateral to the dominant hand. In contrast, Glx was not correlated between hemispheres and did not differ between hemispheres. We further demonstrate goal-directed action preparation is characterized by gain modulation and additive facilitation when a motor representation is selected for a forthcoming action compared to when it is irrelevant. Despite inter-individual variability, SM GABA+ and Glx were not associated with CS I/O at rest or during action preparation. Instead, the SM GABA+/Glx ratio was associated with faster premotor reaction times in the contralateral hand. Below, we discuss these findings in the context of current frameworks of GABAergic mechanisms and goal-directed action preparation in humans.

### Sensorimotor GABA is different between the hemispheres

GABA+ concentrations were positively correlated across hemispheres, with lower levels in the left than right SM cortex. Although the interhemispheric correlation replicates previous findings (Puts et al., 2018), the significant hemispheric difference is novel. The difference was specific to GABA+ and not Glx, although both metabolite concentrations were lower in SM than occipital cortex. Moreover, Glx concentrations were not correlated between left and right SM cortices, indicating the GABA+ correlation is not simply attributable to general properties shared by the voxels, such as the similar head coil proximity and tissue composition. The hemispheric difference in inhibitory tone therefore appears to be driven primarily by GABA+ content. Interestingly, these findings contrast with that of Grewal et al. (2016), who observed no hemispheric differences in GABA+ across frontal, parietal, or occipital regions. Although the authors did not measure SM, a relatively lower inhibitory tone in the dominant SM cortex may reflect a functional difference for motor control. Notably our participants were healthy young adults, in whom hemispheric differences in motor cortical representations are more pronounced (Bernard & Seidler, 2012). Whether the interhemispheric balance of GABA+ changes across the lifespan remains an important question.

### Context-dependent CS I/O computations support goal-directed action preparation

The pattern of preparatory CS gain modulation and inhibition mostly replicated our previously published findings (Wadsley et al., 2025). Specifically, I/O gain increased in the CS pathway to a muscle when it was nonselected or selected (i.e., task-relevant). We also observed evidence of preparatory inhibition when the muscle was task-irrelevant in the form of a reduced I/O maximum and a trending rightward shift in I/O midpoint. Importantly, I/O modulation during preparation differed significantly between selected and irrelevant contexts across all parameters, reflecting a general pattern of enhanced excitability when the representation was selected and inhibition when the representation was irrelevant. The pattern of I/O modulation is consistent with state-dependent gain adjustments that enhance the contrast between task-relevant and background representations (Carandini & Heeger, 2011; Georgopoulos & Stefanis, 2007; Greenhouse, 2022). Here, increased gain of behaviorally relevant representations and suppression of irrelevant representations may improve the signal-to-noise and enhance the fidelity of descending motor commands during action preparation (Stroud et al., 2018; Wadsley et al., 2025).

### Sensorimotor GABA is not associated with CS I/O parameters

We did not observe evidence for our hypothesized relationship between SM GABA+ and CS I/O at rest or during action preparation. Based on our model (Wadsley et al., 2025) and others (Craig & McBain, 2014; Farrant & Nusser, 2005; Ferguson & Cardin, 2020), we hypothesized GABA+ would be positively associated with extent of CS I/O gain modulation and additive inhibition. Our hypothesis was motivated by the modulatory role of inhibition observed in animal visual and auditory sensory cortices (Katzner et al., 2011; Lee & Sherman, 2009; Li et al., 2019; Pinto et al., 2010; Wilent & Contreras, 2005). One possibility for this discrepancy is that MRS-derived GABA+ reflects metabolite pools largely unrelated to physiological processes governing CS pathway excitability. For example, the majority of SM GABA may be involved in stabilizing local cortical networks (Lalwani et al., 2025) and mediating plasticity (Lea-Carnall et al., 2020) rather than moment-to-moment CS I/O adjustments. If only a small proportion of MRS-derived GABA+ is functionally coupled to CS pathway excitability, then MRS may be too coarse to detect a relationship. Consistent with this interpretation, our data have not supported earlier studies reporting correlations between resting CS I/O slope and SM GABA+ (Greenhouse et al., 2017; Stagg, Bestmann, et al., 2011). Notably, those studies used a smaller sample size and expressed GABA+ as a ratio to total creatine.

An alternative explanation is that CS gain and inhibition adjustments do not rely on local cortical GABAergic mechanisms. This interpretation is difficult to reconcile with the plethora of paired-pulse TMS evidence implicating intracortical GABAergic mechanisms within primary motor cortex in action preparation. GABA released by inhibitory interneurons acts through fast GABA_A_ and slower GABA_B_ receptors, which contribute to the regulation of neuronal activity and inhibitory tone, respectively (Chebib & Johnston, 1999; Di Lazzaro et al., 2007; McDonnell et al., 2006). GABA_A_-mediated short-interval intracortical inhibition is modulated in a spatially and temporally specific manner during action selection (Leodori et al., 2019; Stinear & Byblow, 2003), whereas GABA_B_-mediated long-interval intracortical inhibition appears to index more general inhibitory tone and is reduced with voluntary contraction and during action preparation (Bettler et al., 2004; Hammond & Vallence, 2007; Sinclair & Hammond, 2008). Therefore, it is possible that MRS-derived GABA+ concentrations reflect tonic neurometabolite pools insensitive to rapid changes in GABAergic activity that shape preparatory CS excitability. This interpretation is consistent with evidence that GABA_B_-mediated inhibition is not modulated on a trial-by-trial basis by preparatory cues or task dynamics (Cirillo et al., 2018; Wadsley et al., 2019). Techniques capable of measuring more rapid, task-related changes in local GABA, such as functional MRS (Li et al., 2019), may therefore be better positioned to determine whether dynamic GABAergic changes contribute to preparatory CS I/O computations. However, the sensitivity and reliability of these approaches for capturing individual differences remains to be established before their relationships with behavioral outcomes can be assessed meaningfully.

### Sensorimotor inhibitory tone predicts response initiation in contralateral hand

Greater inhibitory tone in the SM cortex contralateral to the responding hand was associated with faster premotor reaction times. We did not observe comparable relationships between GABA+ or Glx measures and premotor or motor reaction times, consistent with previous studies reporting limited associations between MRS metabolite estimates and behavioral measures of reaction time (see Li et al., 2022 for a review). However, the relative inhibitory tone indexed by log(GABA+/Glx) was associated with faster response initiation, suggesting the relative balance between inhibitory and excitatory metabolites in SM cortex are more relevant to response initiation than either metabolite considered in isolation. The absence of a comparable relationship with motor reaction time further suggests that local inhibitory tone may play a greater role in preparatory processes than in the subsequent execution of the prepared response. This interpretation is broadly consistent with evidence that GABAergic mechanisms in sensory and motor cortices contribute to stimulus discrimination or detection (Li et al., 2024). Notably, the association was only significant when the ipsilateral SM cortex was included as a covariate, despite a similar direction of association in models including the contralateral SM alone or with the non-motor occipital control region. This suggests that the relationship may reflect variance in inhibitory tone that is specific to contralateral SM cortex, rather than a general relationship between GABAergic tone and reaction time.

### Limitations

The present study has some limitations that may have reduced our ability to detect associations between MRS GABA+ and CS I/O parameters. First, our MEGA-PRESS acquisition was susceptible to macromolecule contamination of the GABA peak, which may have reduced sensitivity to the hypothesized relationships despite our fitting procedure accounting for this contribution. In addition, the mismatch in TR between the PRESS reference and MEGA-PRESS acquisitions prevented eddy-current correction. We also observed relatively high attrition and excluded left-handed participants to maintain sample homogeneity, resulting in a smaller and potentially less statistically powerful sample with reduced interindividual variability. Finally, CS I/O curves derived from motor-evoked potentials may have limited sensitivity to individual differences despite producing reliable group-level effects, given the inherent variability in MEP amplitude.

### Conclusion

The present study demonstrates that goal-directed action preparation is accompanied by context-dependent modulation of CS multiplicative gain and additive inhibition that is not explained by individual differences in SM GABA+ content. Although SM GABA+ differed between hemispheres and was associated with faster premotor reaction time when considered relative to Glx, it was not related to CS I/O properties at rest or during action preparation. Together, these findings suggest that intrinsic SM GABA content, derived from MRS, may not account for interindividual variability in CS I/O. Future studies combining measures of SM GABA with approaches sensitive to rapid, task-dependent changes in GABAergic activity will be important for determining how local inhibition contributes to the computations supporting goal-directed action preparation.

## Acknowledgments

We thank Hayami Nishio for her help with data collection. This research was supported by NIH grant NINDS R01NS123115.

## Author contributions

C.G.W. and I.G. were responsible for conceptualization. C.G.W., C.H., G.O., R.A.E.N., and I.G. were responsible for methodology. C.G.W., C.H., G.O., and T. N. were responsible for formal analysis. C.G.W., C.H., and I.G. were responsible for investigations. C.G.W. and I.G. were responsible for writing the original draft. C.G.W., G.O., T.N., and I.G. were responsible for reviewing and editing. C.G.W. was responsible for visualization. C.G.W. and I.G. were responsible for supervision. I.G. was responsible for funding acquisition.

## Declaration of the use of AI

AI tools were not used in the planning or conduct of the research but were used to assist with language editing and proofreading of the manuscript.

## Data and code availability

The data and reproducible code supporting the findings of this study are available upon reasonable request, subject to a formal data-sharing agreement.

## Supplementary material

**Supplementary Table 1:** Linear regression coefficients (β) for the association between GABA+, Glx, and log(GABA+/Glx) from RSM on Max, Midpoint, and Slope CS I/O parameters at pre-task and during action preparation.

|  | **Rest** |  |  |  |  | **Preparation** |  |  |  |  |
| **Model** | **β** | **SE** | **t** | **df** | ***P*** | **β** | **SE** | **t** | **df** | ***P*** |
|---|---|---|---|---|---|---|---|---|---|---|
| *Max ~ GABA+* |  |  |  |  |  |  |  |  |  |  |
| RSM | 0.003 | 0.049 | 0.06 | 26 | 0.951 | 0.006 | 0.030 | 0.19 | 26 | 0.851 |
| RSM + LSM | -0.003 | 0.076 | -0.03 | 25 | 0.973 | 0.030 | 0.045 | 0.67 | 25 | 0.511 |
| RSM + OCC | 0.004 | 0.053 | 0.08 | 25 | 0.934 | 0.011 | 0.031 | 0.35 | 25 | 0.727 |
| *Max ~ Glx* |  |  |  |  |  |  |  |  |  |  |
| RSM | 0.009 | 0.049 | 0.19 | 26 | 0.851 | 0.006 | 0.029 | 0.21 | 26 | 0.832 |
| RSM + LSM | 0.005 | 0.050 | 0.09 | 25 | 0.928 | 0.004 | 0.030 | 0.14 | 25 | 0.892 |
| RSM + OCC | 0.016 | 0.050 | 0.33 | 25 | 0.748 | 0.005 | 0.031 | 0.17 | 25 | 0.866 |
| *Max ~ log(GABA+/Glx)* |  |  |  |  |  |  |  |  |  |  |
| RSM | 0.001 | 0.049 | 0.03 | 26 | 0.979 | 0.002 | 0.030 | 0.08 | 26 | 0.937 |
| RSM + LSM | 0.010 | 0.055 | 0.18 | 25 | 0.857 | 0.013 | 0.033 | 0.39 | 25 | 0.701 |
| RSM + OCC | 0.004 | 0.050 | 0.08 | 25 | 0.936 | 0.000 | 0.030 | 0.01 | 25 | 0.990 |
| *Midpoint ~ GABA+* |  |  |  |  |  |  |  |  |  |  |
| RSM | 1.086 | 2.505 | 0.43 | 26 | 0.668 | -0.002 | 0.006 | -0.33 | 26 | 0.743 |
| RSM + LSM | 3.955 | 3.784 | 1.05 | 25 | 0.306 | -0.004 | 0.010 | -0.45 | 25 | 0.656 |
| RSM + OCC | 0.362 | 2.649 | 0.14 | 25 | 0.892 | -0.005 | 0.007 | -0.71 | 25 | 0.484 |
| *Midpoint ~ Glx* |  |  |  |  |  |  |  |  |  |  |
| RSM | 1.793 | 2.490 | 0.72 | 26 | 0.478 | -0.005 | 0.006 | -0.86 | 26 | 0.397 |
| RSM + LSM | 2.100 | 2.538 | 0.83 | 25 | 0.416 | -0.006 | 0.006 | -0.91 | 25 | 0.370 |
| RSM + OCC | 1.051 | 2.444 | 0.43 | 25 | 0.671 | -0.007 | 0.006 | -1.06 | 25 | 0.299 |
| *Midpoint ~ log(GABA+/Glx)* |  |  |  |  |  |  |  |  |  |  |
| RSM | -0.169 | 2.514 | -0.07 | 26 | 0.947 | 0.003 | 0.006 | 0.46 | 26 | 0.648 |
| RSM + LSM | -0.638 | 2.807 | -0.23 | 25 | 0.822 | 0.004 | 0.007 | 0.62 | 25 | 0.540 |
| RSM + OCC | -0.320 | 2.541 | -0.13 | 25 | 0.901 | 0.003 | 0.006 | 0.46 | 25 | 0.649 |
| *Slope ~ GABA+* |  |  |  |  |  |  |  |  |  |  |
| RSM | -0.020 | 0.083 | -0.24 | 26 | 0.811 | -0.027 | 0.087 | -0.31 | 26 | 0.760 |
| RSM + LSM | -0.062 | 0.127 | -0.49 | 25 | 0.627 | 0.046 | 0.132 | 0.35 | 25 | 0.732 |
| RSM + OCC | -0.006 | 0.088 | -0.07 | 25 | 0.944 | 0.025 | 0.087 | 0.29 | 25 | 0.773 |
| *Slope ~ Glx* |  |  |  |  |  |  |  |  |  |  |
| RSM | -0.125 | 0.079 | -1.59 | 26 | 0.125 | -0.021 | 0.087 | -0.24 | 26 | 0.809 |
| RSM + LSM | -0.122 | 0.081 | -1.50 | 25 | 0.147 | -0.019 | 0.089 | -0.21 | 25 | 0.832 |
| RSM + OCC | -0.087 | 0.070 | -1.25 | 25 | 0.224 | -0.003 | 0.088 | -0.04 | 25 | 0.971 |
| *Slope ~ log(GABA+/Glx)* |  |  |  |  |  |  |  |  |  |  |
| RSM | 0.043 | 0.082 | 0.53 | 26 | 0.601 | -0.032 | 0.087 | -0.37 | 26 | 0.718 |
| RSM + LSM | 0.033 | 0.092 | 0.36 | 25 | 0.722 | -0.018 | 0.097 | -0.19 | 25 | 0.851 |
| RSM + OCC | 0.058 | 0.075 | 0.78 | 25 | 0.442 | -0.036 | 0.088 | -0.41 | 25 | 0.684 |

β, standardized regression coefficient; SE, standard error; df, degrees of freedom; p, two-tailed p-value. GABA+, gamma-aminobutyric acid; Glx, glutamate + glutamine; LSM, left sensorimotor cortex; RSM, right sensorimotor cortex; OCC, occipital cortex.

**Supplementary Table 2:** Linear regression coefficients (β) for the association between GABA+, Glx, and log(GABA+/Glx) from RSM and premotor and motor components of reaction time in the left hand.

|  | **Premotor** |  |  |  |  | **Motor** |  |  |  |  |
| **Model** | **β** | **SE** | **t** | **df** | ***P*** | **β** | **SE** | **t** | **df** | ***P*** |
|---|---|---|---|---|---|---|---|---|---|---|
| *RT ~ GABA+* |  |  |  |  |  |  |  |  |  |  |
| RSM | -0.036 | 0.021 | -1.71 | 26 | 0.098 | -0.036 | 0.024 | -1.52 | 26 | 0.140 |
| RSM + LSM | -0.057 | 0.032 | -1.78 | 25 | 0.087 | -0.065 | 0.035 | -1.82 | 25 | 0.081 |
| RSM + OCC | -0.025 | 0.021 | -1.16 | 25 | 0.255 | -0.037 | 0.025 | -1.47 | 25 | 0.155 |
| *RT ~ Glx* |  |  |  |  |  |  |  |  |  |  |
| RSM | -0.008 | 0.022 | -0.35 | 26 | 0.727 | -0.013 | 0.024 | -0.55 | 26 | 0.589 |
| RSM + LSM | -0.003 | 0.022 | -0.12 | 25 | 0.909 | -0.012 | 0.025 | -0.49 | 25 | 0.632 |
| RSM + OCC | 0.000 | 0.021 | -0.01 | 25 | 0.988 | -0.011 | 0.025 | -0.45 | 25 | 0.658 |
| *RT ~ log(GABA+/Glx)* |  |  |  |  |  |  |  |  |  |  |
| RSM | -0.037 | 0.021 | -1.79 | 26 | 0.085 | -0.038 | 0.023 | -1.62 | 26 | 0.118 |
| RSM + LSM | **-0.052** | **0.022** | **-2.35** | **25** | **0.027** | -0.043 | 0.026 | -1.63 | 25 | 0.115 |
| RSM + OCC | -0.037 | 0.021 | -1.75 | 25 | 0.092 | -0.038 | 0.024 | -1.58 | 25 | 0.126 |

β, standardized regression coefficient; SE, standard error; df, degrees of freedom; p, two-tailed p-value. GABA+, gamma-aminobutyric acid; Glx, glutamate + glutamine; LSM, left sensorimotor cortex; RSM, right sensorimotor cortex; OCC, occipital cortex.

